# The LfrA efflux pump mediates tolerance to quaternary ammonium compounds in *Mycobacterium abscessus*

**DOI:** 10.64898/2026.11.29.770022

**Authors:** Amelia A. Ablett, Paige H. Bosworth, Riku Ishikawa, Ian L. Sparks, Norimitsu Inoue, Yasu S. Morita

**Author notes:** To whom correspondence should be addressed: Department of Microbiology, University of Massachusetts, 639 North Pleasant Street, Amherst MA 01003, USA. Current Addresses: Amelia A. Ablett, Brigham and Women’s Hospital, Boston, MA, USA. Ian L. Sparks, University of Colorado, Aurora, CO, USA.

## Abstract

Nontuberculous mycobacterial (NTM) infections have become an increasing health concern in recent years, with *Mycobacterium abscessus* being the second most frequent causative agent of NTM pulmonary disease. *M. abscessus* has high intrinsic resistance to many disinfectants and currently used antimycobacterial drugs, contributing to its rising prevalence in healthcare settings. Quaternary ammonium compounds (QACs) are widely used disinfectants in healthcare and industrial settings. Acquired tolerance to these compounds has been reported in several pathogenic bacterial species, indicating a need to understand QAC tolerance mechanisms. Here, we isolated QAC-tolerant *Mycobacterium smegmatis* mutants using a transposon library and identified transposon insertions in *MSMEG_6223*, the gene encoding LfrR, a TetR-like transcriptional repressor. This gene was located immediately upstream of *MSMEG_6225*, which encodes LfrA, a multidrug efflux pump that confers tolerance to fluoroquinolones and cationic dyes in *M. smegmatis*. We showed that the transcriptional activation of *lfrA* through genetic manipulation or addition of ethidium bromide as an inducer increased tolerance to QACs in *M. smegmatis*. Furthermore, two observations indicate that *M. abscessus MAB_2958* is the functional ortholog of *M. smegmatis lfrA*. First, overexpression of *M. abscessus lfrA* in *M. smegmatis* increased tolerance to QACs. Second, disruption of *M. abscessus lfrA* expression using CRISPRi increased the susceptibility of *M. abscessus* to QACs. Taken together, our study identified LfrA-mediated efflux as a conserved mechanism of QAC tolerance across two mycobacterial species, revealing a vulnerability in current disinfectant strategies and a potential target for improving infection control against *M. abscessus*.

## Introduction

Nontuberculous mycobacterial (NTM) diseases represent a rising global health threat, with U.S. pulmonary cases increasing by more than 6% from 2010 to 2019 (1, 2). Of particular concern is *Mycobacterium abscessus*, a soil and water-dwelling microbe that readily contaminates hospital water supplies. This pathogen is often acquired nosocomially by immunocompromised patients with lung abnormalities. Treatment is complicated by the bacterium’s complex mycomembrane, which limits drug permeability, its ability to enter a dormant persister state, and other intrinsic resistance mechanisms, including a repertoire of drug efflux pumps (3–5). Skin and soft tissue infections are another route of infection that is frequently linked to surgical procedures and is thought to be due at least partially to the pathogen’s high resistance to common disinfectants (6).

Prevention of NTM diseases has become increasingly difficult due to the intrinsic resistance of *M. abscessus* to many commonly used disinfectants (6–8). Quaternary ammonium compounds (QACs) are a class of antiseptics that are widely used within healthcare and industrial settings (9–13). They are proposed to act through the central nitrogen cation, which binds to the negatively charged lipid membrane of bacterial cells, and subsequently inserting their hydrophobic side chains into the membrane (14–16). This amphipathic property of QACs disrupts the plasma membrane of pathogens and kills the cell. QACs are found primarily in healthcare settings, but are also used in industrial processes, food production, and consumer products, where they act as surfactants, disinfectants, and preservatives.

The COVID-19 pandemic heightened the widespread use of disinfectants, providing ample opportunity for many bacterial pathogens to acquire resistance or tolerance (17, 18). Tolerance to QACs, such as benzalkonium chloride (BKC) and cetrimide, has long been recognized in bacteria, such as *Escherichia coli* and *Pseudomonas* species (19, 20), but is now increasingly reported among other bacterial pathogens (15, 21). QAC tolerance has also been reported in certain NTM species, including *M. abscessus* (22). A particular concern is that the tolerance mechanisms against QACs and antibiotics are often shared (21, 23, 24). Methods of antiseptic tolerance, which have been reported in several bacteria, include modifying membrane fluidity, increasing efflux pump activity, or decreasing porin expression (11, 21, 23). These observations of potential cross-tolerance highlight the need for a better understanding of the functionality of QACs and their interactions with mycobacterial proteins.

With a long-term goal of limiting excess use of QACs that could lead to further tolerance against other antimicrobial agents, this study aims to identify mechanisms of tolerance to commonly used QACs within two nontuberculous mycobacterial species, including the clinically relevant pathogen *M. abscessus*. Through transposon mutant isolation and genetic manipulation, we define the conserved role of a major facilitator superfamily efflux pump in QAC tolerance.

## Results

### Transposon insertion in genes encoding for a porin and a transcriptional repressor of an efflux pump confer QAC tolerance in *Mycobacterium smegmatis*

We first determined the minimum inhibitory concentrations (MICs) of five commonly used QACs against *M. smegmatis* and *M. abscessus* using a resazurin-based colorimetric growth assay as before (25, 26). BKC was generally more effective against *M. smegmatis* and *M. abscessus* compared to other QACs, including benzethonium chloride (BTC), cetyltrimethylammonium bromide (CTAB), didecyldimethylammonium chloride (DDAC), and hexadecylpyridinium chloride (HPC), with similar susceptibility trends observed between the two species for the other QACs (**Table 1**).

**Table 1.**
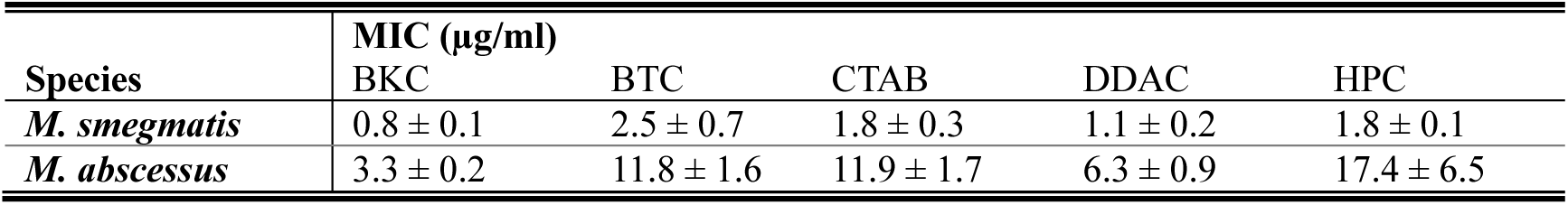
MIC of *Mycobacterium* species against QACs. MIC was determined by a resazurin reduction assay of planktonic cultures grown in Middlebrook 7H9 medium. Average MICs and standard error of biological triplicates are shown. BKC, benzalkonium chloride; BTC, benzethonium chloride; CTAB, cetyltrimethylammonium bromide; DDAC, didecyldimethylammonium chloride; HPC, hexadecylpyridinium chloride.

|  | **MIC (µg/ml)** |  |  |  |  |
| **Species** | BKC | BTC | CTAB | DDAC | HPC |
|---|---|---|---|---|---|
| ***M. smegmatis*** | 0.8 ± 0.1 | 2.5 ± 0.7 | 1.8 ± 0.3 | 1.1 ± 0.2 | 1.8 ± 0.1 |
| ***M. abscessus*** | 3.3 ± 0.2 | 11.8 ± 1.6 | 11.9 ± 1.7 | 6.3 ± 0.9 | 17.4 ± 6.5 |

To provide mechanistic insights for mycobacterial tolerance to QACs, we isolated QAC-tolerant mutants using *M. smegmatis*, a nonpathogenic model for *Mycobacterium tuberculosis* and other NTM pathogens (27). To determine the MIC of BKC for *M. smegmatis* when grown on Middlebrook 7H10 agar plates, we plated about 400 colony forming units (CFUs) of wildtype *M. smegmatis* on plates containing varying concentrations of BKC and found that wildtype *M. smegmatis* could not grow on 0.25 µg/ml BKC (**Fig. 1A**). We then plated a transposon mutant library on plates containing 1.0 µg/ml BKC and isolated 24 colonies as BTC-tolerant mutants. We chose 15 mutants, confirmed the tolerance of these mutants to BKC by measuring the zone of inhibition (**Fig. 1B**), and determined the transposon insertion sites (**Table 2**). Ten out of 15 isolated mutants had insertions in either *mspA* or *lfrR*, likely conferring loss of function mutations.

**Figure 1.**
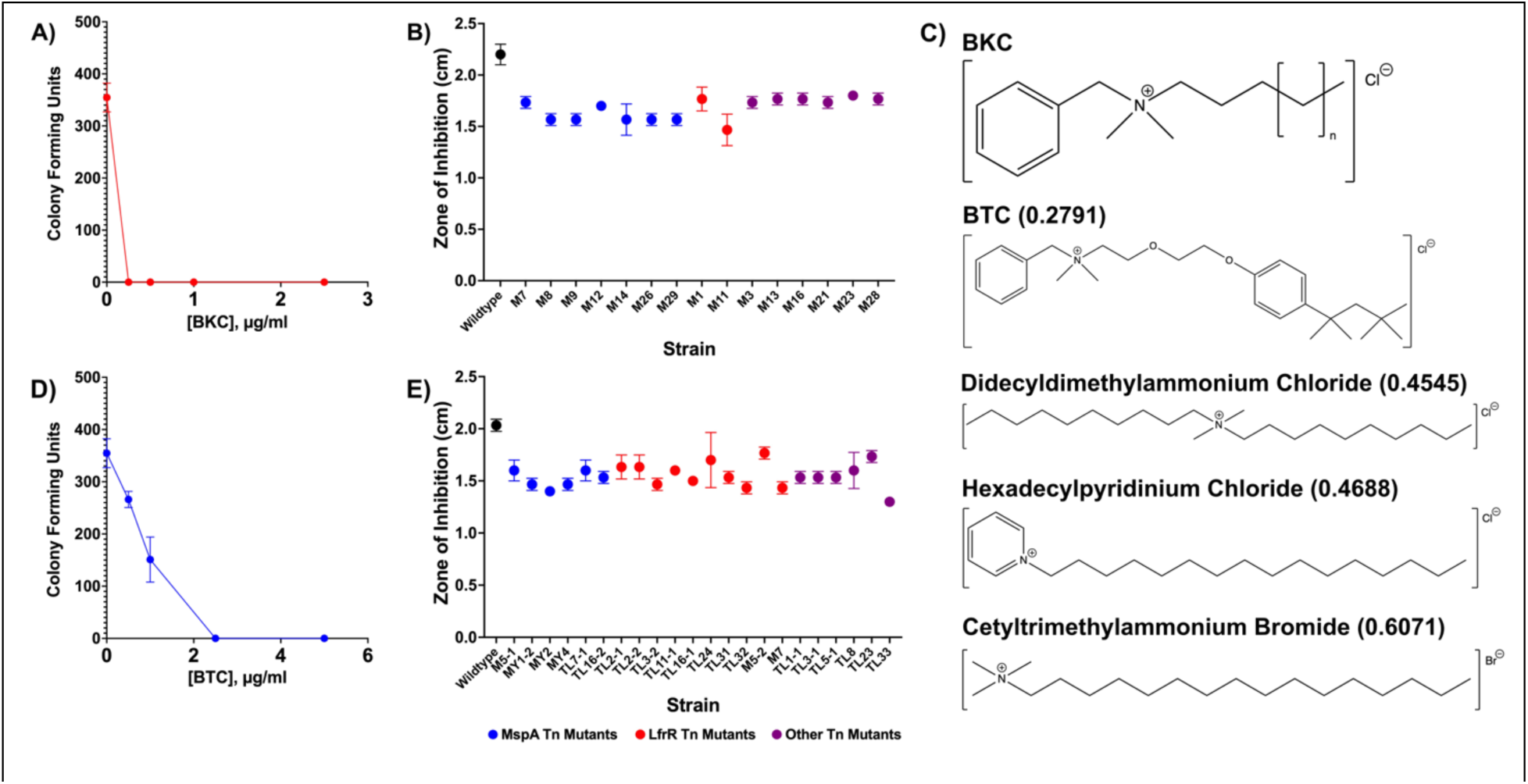
Isolation of M. smegmatis mutants tolerant to BKC and BTC. **A)** BKC sensitivity of M. smegmatis grown on an agar plate. Cells were plated on Middlebrook 7H10 agar containing BKC. Visible colonies were counted after 3-day incubation at 37°C in biological triplicates. **B)** Zone of inhibition measurements of transposon mutants. Cells were spread on Middlebrook 7H10 agar and exposed to a paper disk containing 1.0 mg/ml BKC. Experiments were performed in triplicate, and average zone-of-inhibitions and standard deviations are displayed. **C)** Chemical structure of BKC, BTC, HPC, DDAC, and CTAB. Structural similarity between compounds was compared using the calculated Maximum Common Substrate (MCS) Tanimoto coefficient from ChemMine Tools (28). A Tanimoto score for each compound in comparison to BKC is indicated. **D)** BTC sensitivity of M. smegmatis grown on an agar plate. Experiments were done as in panel A. **E)** Zone of inhibition measurements of transposon mutants. Cells were spread on Middlebrook 7H10 agar and exposed to a paper disk containing 5.0 mg/ml BTC. Experiments were performed in triplicate, and average zone-of-inhibitions and standard deviations are displayed.

**Table 2.** Transposon insertions for BKC tolerant transposon mutants. For each gene found to be disrupted in BKC-tolerant transposon mutant, the number of insertion sites and isolated mutants are displayed. Most isolated mutants were found to have insertions in *lfrR* or *mspA.* One transposon mutant (included with the MSMEG_0965 mutants) was found to have an insertion 100 base pairs downstream of the MSMEG_0965 stop codon.

| **Gene** | **Product** | **# of Mutants** | **# of Insertion Sites** |
|---|---|---|---|
| MSMEG_0965 | MspA Porin | 8 | 4 |
| MSMEG_6223 | LfrR TetR family protein transcriptional repressor | 2 | 1 |
| MSMEG_0220 | Monoglyceride lipase | 1 | 1 |
| MSMEG_5721 | Acetyl-CoA acetyltransferase | 1 | 1 |
| MSMEG_1878 | Mycobacterial-specific protein Y | 1 | 1 |
| MSMEG_0233 | Lipoprotein Lpps | 1 | 1 |
| MSMEG_3935 | Conserved hypothetical protein | 1 | 1 |

To test if these tolerance mechanisms were specific to BKC or were mechanisms of more general QAC tolerance, we sought to identify transposon mutants that were tolerant to another QAC that is structurally distinct from BKC. We determined the Tanimoto coefficient of four QACs (tested in **Table 1**) relative to BKC. The coefficient of 0.2791 for BTC was the lowest, compared to the three other QACs which ranged from 0.4545 to 0.6071 (**Fig. 1C**). Therefore, we chose BTC for further testing as it is the QAC most structurally distinct from BKC. We plated about 400 CFUs of wildtype *M. smegmatis* on plates containing varying concentrations of BTC and found that wildtype *M. smegmatis* could not grow on 2.5 µg/ml BTC (**Fig. 1D**). We then plated the transposon library on 2.5 µg/ml or 5 µg/ml BTC agar plates and isolated 51 mutants. We confirmed the tolerance for 22 mutants by the zone-of-inhibition assay (**Fig. 1E**) and determined the transposon insertion sites (**Table 3**). We again identified most of the insertions within *mspA* or *lfrR*, suggesting that these two genes play important roles in QAC tolerance in *M. smegmatis*. Interestingly, across all of the isolated *lfrR* mutants, there was only one TA site the transposon inserted into, while the *mspA* mutants showed four separate sites of insertion throughout the gene (**Tables 2 and 3**).

**Table 3.**
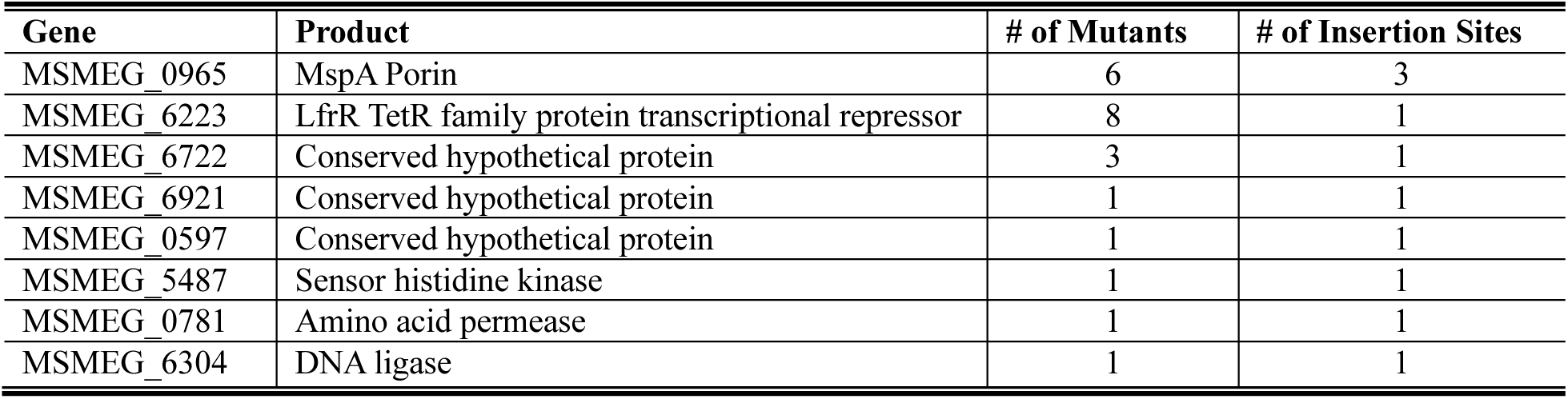
Transposon insertions for BTC tolerant transposon mutants. For each gene found to be disrupted in BTC-tolerant transposon mutants, the number of insertion sites and isolated mutants are displayed. Fourteen out of 22 isolated mutants were found to have insertions in *lfrR* or *mspA*.

| **Gene** | **Product** | **# of Mutants** | **# of Insertion Sites** |
|---|---|---|---|
| MSMEG_0965 | MspA Porin | 6 | 3 |
| MSMEG_6223 | LfrR TetR family protein transcriptional repressor | 8 | 1 |
| MSMEG_6722 | Conserved hypothetical protein | 3 | 1 |
| MSMEG_6921 | Conserved hypothetical protein | 1 | 1 |
| MSMEG_0597 | Conserved hypothetical protein | 1 | 1 |
| MSMEG_5487 | Sensor histidine kinase | 1 | 1 |
| MSMEG_0781 | Amino acid permease | 1 | 1 |
| MSMEG_6304 | DNA ligase | 1 | 1 |

### Overexpression of LfrA efflux pump confers increased tolerance to BKC and BTC

MspA is the most abundant outer membrane porin in *M. smegmatis* (29), and loss-of-function mutations may reduce QAC permeability across the outer membrane. In contrast, LfrR represses the plasma membrane efflux pump LfrA (30), so we hypothesized that transposon insertion in *lfrR* would disrupt this repression, leading to constitutive *lfrA* (MSMEG_6225) expression. In this study, we chose to focus on the *lfrR::*Tn mutants as it was one of the most frequent mutants isolated from this screening. As all the *lfrR::*Tn mutants shared the same transposon insertion site, we selected one of them (TL2-1) as a representative strain for further testing. To test if *lfrA* was being overexpressed due to disruption of *lfrR*, we performed RT-qPCR on the TL2-1 *lfrR*::Tn mutant and confirmed that *lfrA* was upregulated 25-fold compared to wildtype (**Fig. 2A**). To clarify the role of LfrA overexpression in QAC tolerance, we constructed a *lfrA* overexpression vector, pMUM418, using pMV361, an integrative plasmid with gene expression driven by the strong HSP60 promoter (31). We transformed wildtype *M. smegmatis* with this plasmid to create a mutant overexpressing *lfrA* (LfrA OE) to recapitulate the transposon-induced phenotype. We performed RT-qPCR on the LfrA OE strain and confirmed that *lfrA* was being overexpressed 44-fold compared to wildtype (**Fig. 2A**). When constructing pMUM418, we cloned *lfrA* with a hemagglutinin (HA) epitope tag fused at the C-terminus. Therefore, to confirm the production of LfrA-HA, whole cell lysates of wildtype and the LfrA OE strains were separated using SDS-PAGE and the protein was detected by western blot using an anti-HA antibody. We detected no band in the wildtype cell lysate and a single band around 45 kDa in the LfrA OE cell lysate (**Fig. 2B**). The observed band migrated further than expected, as the molecular weight for LfrA-HA is 52.6 kDa, which we interpret was due to LfrA being a hydrophobic polytopic membrane protein, which often migrates faster than expected molecular weight on SDS-PAGE (32, 33).

**Figure 2.**
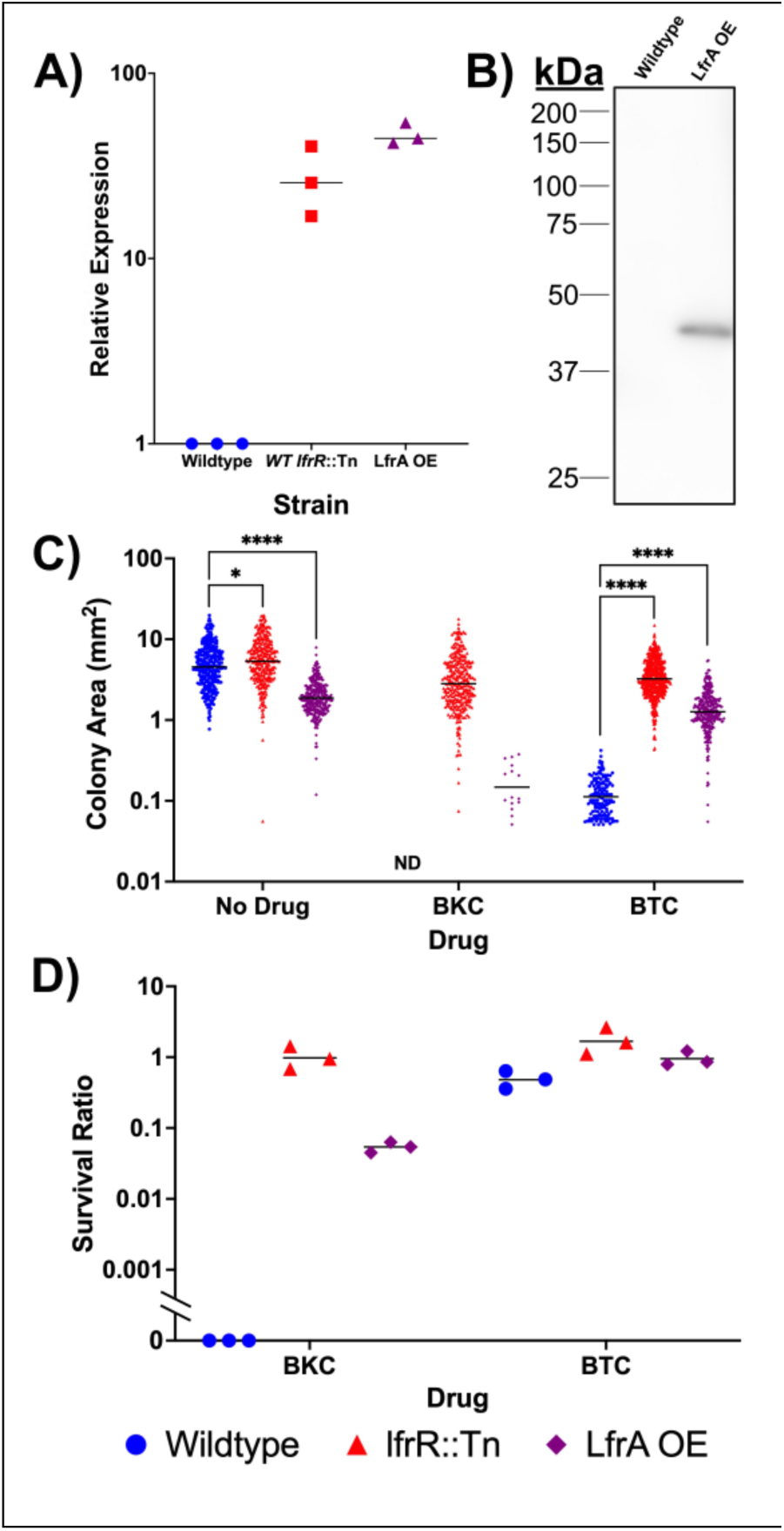
Overexpression of lfrA in M. smegmatis confers increased tolerance to BKC and BTC. **A)** Relative expression of lfrA normalized to expression of the housekeeping gene, gyrB. **B)** Western blot analysis of crude cell lysates from wildtype M. smegmatis and LfrA OE. LfrA is C-terminally tagged with a HA epitope, which was detected using an anti-HA antibody. The expected molecular weight of LfrA-HA is 52.6 kDa. **C)** Colony size analysis of wildtype M. smegmatis, lfrR::Tn, and LfrA OE on Middlebrook 7H10 agar plates containing 1 µg/ml of BKC or BTC. The same number of colonies were plated on each plate. Statistical significance was determined using a Kruskal-Wallis test for 300 randomly selected colony measurements (when more than 300 colonies were available), followed by a Dunn’s test to determine P value. For no drug; n = 684 for wildtype, n = 625 for lfrR::Tn, n = 1,183 for Lfa OE. For BKC; n = 0 for wildtype, n = 563 for lfrR::Tn, n = 64 for LfrA OE. For BTC; n = 331 for wildtype, n = 965 for lfrR::Tn, n = 1,131 for LfrA OE. *, P < 0.05; ****, P < 0.0001. Statistical comparison was not done for BKC due to lack of colonies from wildtype (ND, not detected). **D)** Survival ratio of wildtype M. smegmatis, lfrR::Tn, and LfrA OE calculated from colony size analysis shown in panel C. Ratios were calculated using the total number of colonies observed on plates containing BKC or BTC compared to the number on the no drug control plate.

Using the same TL2-1 *lfrR*::Tn mutant and LfrA OE, we analyzed tolerance to QACs by comparing colony size when strains were grown on Middlebrook 7H10 agar containing BKC or BTC. When wildtype, *lfrR*::Tn, and LfrA OE were grown on Middlebrook 7H10 containing no QACs, they showed average colony areas of 4.5, 5.3, and 1.9 mm^2^ respectively. When 1 µg/ml BKC was added to the plates, no colonies were observed for the wildtype, whereas *lfrR*::Tn and LfrA OE displayed increased tolerance with average colony areas of 2.8 and 0.1 mm^2^ respectively (**Fig. 2C**). Similarly, when 1 µg/ml BTC was added to the plates, the average colony area for wildtype dropped to 0.1 mm^2^, while colony area on the BTC plates remained relatively similar to the no QAC plate for *lfrR*::Tn and LfrA OE at 3.2 and 1.3 mm^2^. LfrA OE showed increased tolerance to BKC and BTC compared to wildtype but also displayed a slight growth defect overall and did not reach the level of tolerance seen from *lfrR*::Tn, implying the toxicity of excessive overexpression. In addition to the differential colony areas between the wildtype and mutants, the wildtype showed fewer colonies on the QAC containing plates even though the same number of colonies were plated. As another measure of tolerance, we calculated the survival ratio of the three strains using the total number of colonies seen on the QAC-containing plates compared to the no drug plate. The calculated survival ratios recapitulated the results of the colony size analysis, showing increased survival of both *lfrR*::Tn and LfrA OE in comparison to the wildtype for both BKC and BTC (**Fig. 2D**).

### Overexpression of *M. abscessus* LfrA ortholog confers tolerance to BKC and BTC in *M. smegmatis*

Previous research has characterized efflux pumps in *M. abscessus* as a part of the intrinsic resistome that confers resistance against a variety of antimycobacterial drugs (3, 34–39). Similar to our LfrR transposon mutant, mutations in the MAB_2299c TetR repressor have resulted in upregulation of the MAB_2300-MAB_2301 gene cluster, which encodes the MmpS/MmpL efflux pump. Upregulation of this gene cluster was shown to confer cross-resistance to clofazimine and bedaquiline in *M. abscessus* (40, 41). *M. smegmatis* LfrA shares 39.43% amino acid identity with MAB_2958, another putative efflux pump (**Fig. 3A**). AlphaFold3 prediction of the two proteins also showed a close alignment of the tertiary structures (**Fig. 3B**). Transcription of *MAB_2958* is slightly upregulated when *M. abscessus* is exposed to clarithromycin (37), but the gene deletion did not make the mutant more susceptible to clarithromycin or other anti-mycobacterial drugs (39). To investigate the role of this efflux pump in QAC tolerance, we overexpressed a HA-tagged MAB_2958 in wildtype *M. smegmatis* (MAB_2958 OE). We first confirmed expression of MAB_2958-HA as we did for the *M. smegmatis* LfrA-HA OE strain, using cell lysates from wildtype and the MAB_2958 OE. We detected the HA-tagged MAB_2958 using an anti-HA antibody and observed a single band around 37 kDa from the MAB_2958 OE and no bands from the wildtype (**Fig. 3C**). The expected molecular weight for MAB_2958-HA is 53 kDa and like *M. smegmatis* LfrA-HA, we observed the band migrating further than expected likely due to its hydrophobic nature.

**Figure 3.**
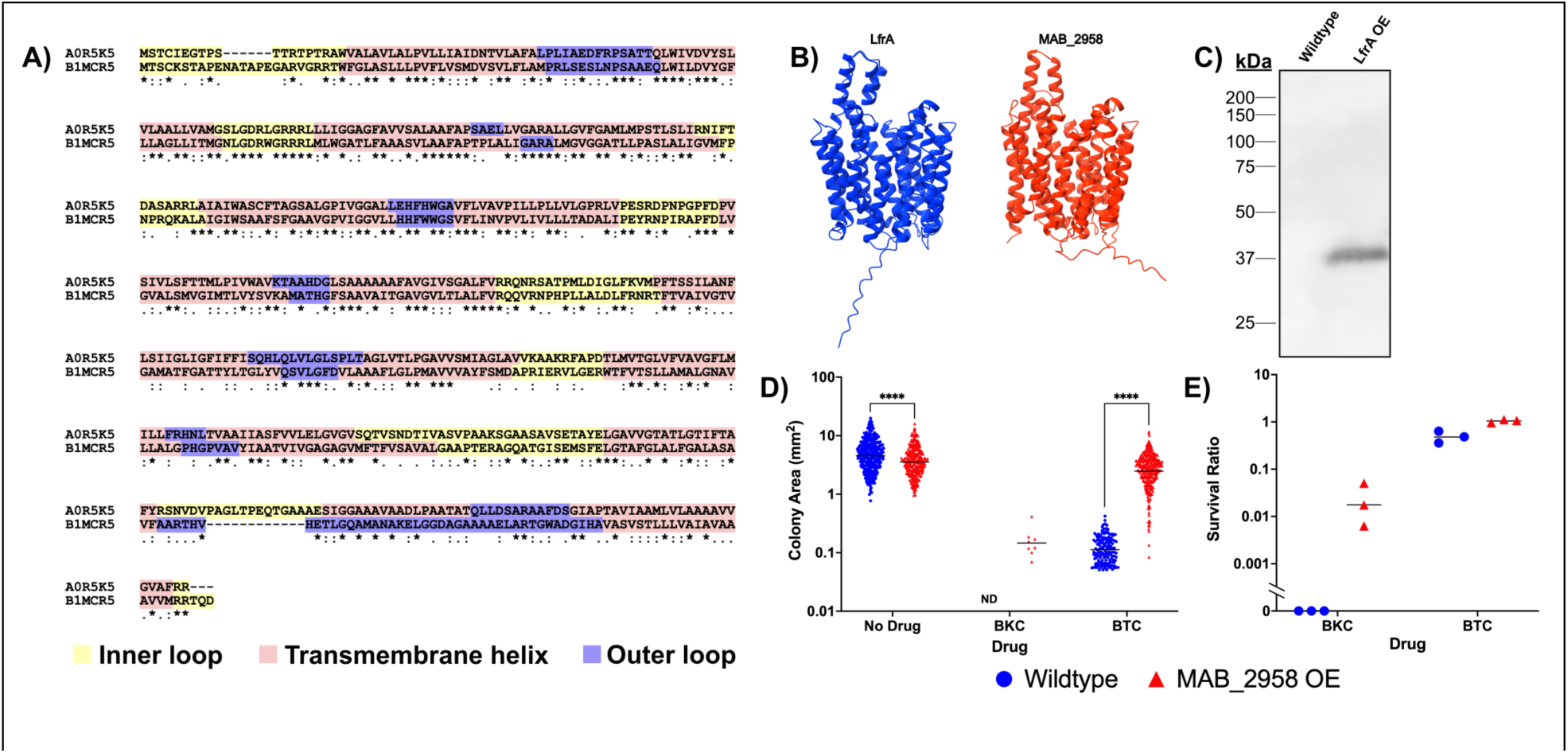
Overexpression of *M. abscessus* LfrA ortholog confers tolerance to BKC and BTC when overexpressed in *M. smegmatis.* **A)** Multiple sequence alignment of *M. smegmatis* LfrA (MSMEG_6225, A0R5K5) and *M. abscessus* MAB_2958 (B1MCR5) using TM-COFFEE (42). **B)** AlphaFold 3 predictions of LfrA and MAB_2958 show structural similarity between the two proteins. **C)** Western blot analysis of crude cell lysates from wildtype *M. smegmatis* and MAB_2958 OE. MAB_2958 is C-terminally tagged with an HA epitope which was detected using an anti-HA antibody. The expected molecular weight of MAB_2958-HA is 53 kDa. **D)** Colony size analysis of wildtype *M. smegmatis* and MAB_2958 OE on Middlebrook 7H10 agar plates containing 1 µg/ml of BKC or BTC. Statistical significance was determined using a Kruskal-Wallis test for 300 randomly selected colony measurements (when more than 300 colonies were available), followed by a Dunn’s test to determine *P* value. For the no drug group, n = 684 for wildtype, n = 1,095 for MAB_2958 OE. For BKC; n = 0 for wildtype, n = 28 for MAB_2958 OE. For BTC; n = 331 for wildtype, n = 1,145 for MAB_2958 OE. ****, *P* < 0.0001. Statistical comparison was not done for BKC due to lack of colonies from wildtype (ND, not detected). **E)** Survival ratio of wildtype *M. smegmatis* and MAB_2958 OE calculated from colony size analysis shown in panel D. Ratios were calculated using the total number of colonies observed on plates containing BKC or BTC compared to the number on the no drug control plate.

Using colony size as a measurement of tolerance, we then showed that overexpression of MAB_2958 confers increased tolerance to BKC and BTC. Both strains showed relatively similar colony areas when plated on Middlebrook 7H10 agar with no drugs, with mean colony areas of 4.5 and 3.6 mm^2^ for wildtype and MAB_2958 OE, respectively. When 1 µg/ml BKC was added to the plates, it completely prevented growth of the wildtype (**Fig. 3D**). In contrast, the growth of MAB_2958 OE was reduced but some colonies were still observed with a mean area of 0.1 mm^2^ (**Fig. 3D**). Similarly, when 1 µg/ml of BTC was added to the plates, the mean colony area for the wildtype dropped to 0.1 mm^2^ but remained higher for MAB_2958 OE at 2.5 mm^2^. Like what was observed for *lfrR*::Tn and LfrA OE *M. smegmatis* strains in comparison to wildtype, the survival ratio of MAB_2958 OE *M. smegmatis* was higher than wildtype for both BKC and BTC (**Fig. 3E**).

### Inducible knockdown of *MAB_2958* increases susceptibility of *M. abscessus* to BKC and BTC

To investigate the role of this efflux pump in QAC tolerance in *M. abscessus*, we introduced an anhydrotetracycline (aTc)-inducible MAB_2958 CRISPRi knockdown construct into a wildtype *M. abscessus* background. We first confirmed the knockdown of MAB_2958 using RT-qPCR to measure the fold change in expression of *MAB_2958* in the knockdown strain and wildtype *M. abscessus* grown with or without aTc. Fold change for the knockdown and wildtype grown with aTc was normalized to wildtype grown without aTc. Addition of aTc to the wildtype cultures did not impact the levels of *MAB_2958* expression substantially, and the knockdown mutant expressed *MAB_2958* at the level comparable to the wildtype in the absence of aTc (**Fig. 4A**). When knockdown of *MAB_2958* was induced by the addition of aTc, we observed an approximately 6-fold reduction in *MAB_2958* expression (**Fig. 4A**). We again measured QAC tolerance using colony area measurements of the four cultures grown on Middlebrook 7H10 agar containing BKC or BTC. As expected, when the knockdown of *MAB_2958* was induced, we observed increased sensitivity to both BKC and BTC compared to the uninduced knockout strain (**Fig. 4B**). The average colony area on BKC plates decreased from 1.2 to 0.4 mm^2^ when the knockdown was induced, and a similar trend was observed on BTC plates (2.05 to 0.96 mm^2^). There was no significant difference in sensitivity for the wildtype when grown with or without aTc (**Fig. 4B**).

**Figure 4.**
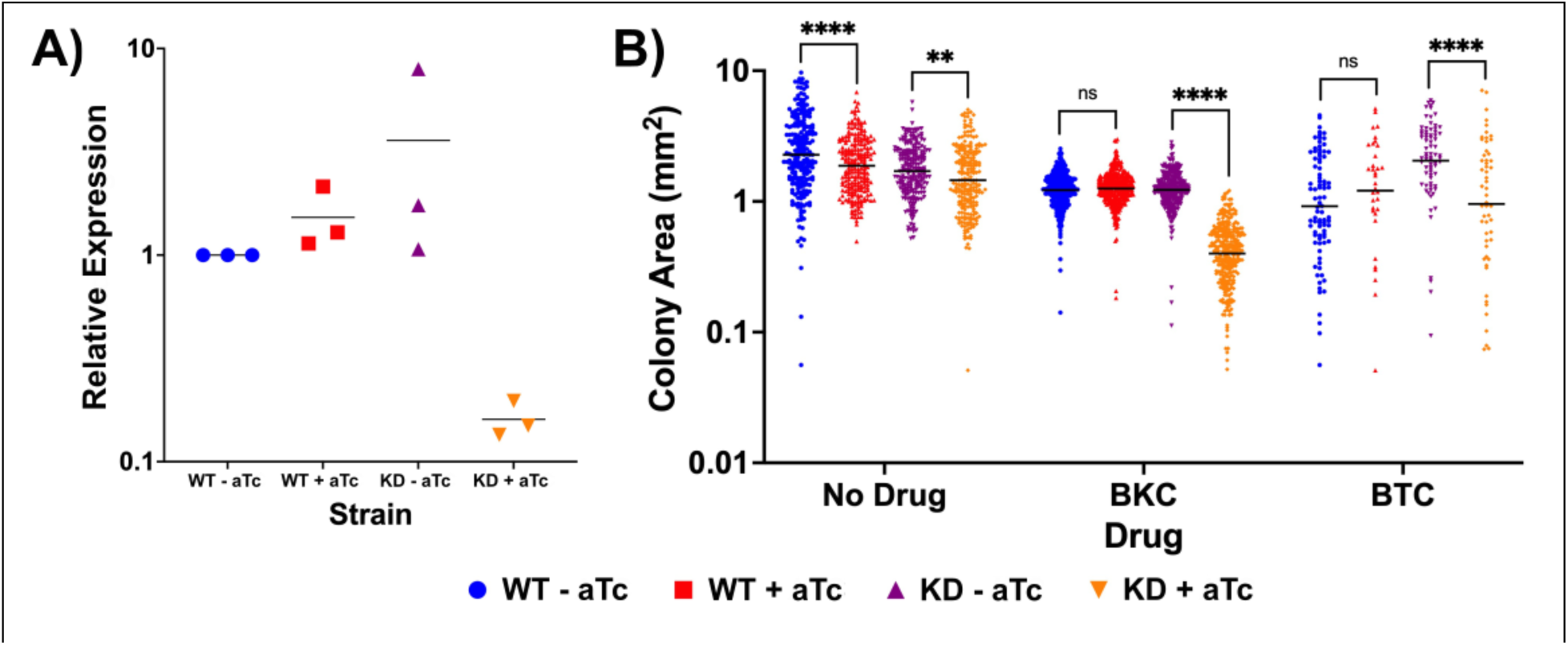
Knockdown of *MAB_2958* expression in *M. abscessus* confers increased susceptibility to BKC and BTC. **A)** Relative expression of *MAB_2958* normalized to expression of the housekeeping gene, *gyrB*. **B)** Colony size analysis of wildtype *M. abscessus* and the *MAB_2958* knockdown (KD) on Middlebrook 7H10 agar plates containing 2.5 μg/ml BKC or 5 μg/ml of BTC. Statistical significance was determined using a Kruskal-Wallis test for 225 randomly selected colony measurements (when more than 225 colonies were available), followed by a Dunn’s test to determine *P* value. ****, *P* < 0.001; **, *P* < 0.01; ns, not significant. For the no drug group; n = 995 for wildtype – aTc, n = 875 for wildtype + aTc, n = 721 for KD – aTc, n = 428 for KD + aTc. For BKC; n = 1,015 for wildtype - aTc, n = 1,190 for wildtype + aTc, n = 691 for KD - aTc, n = 505 for KD + aTc. For BTC; n = 297 for wildtype - aTc, n = 163 for wildtype + aTc, n = 326 for KD - aTc, n = 88 for KD + aTc.

### Expression of LfrA induced by ethidium bromide confers tolerance to BKC and BTC

Certain substrates of LfrA are known to induce its expression through physical interaction with LfrR, but not all compounds effluxed by LfrA are able to induce its expression (30). To test the role of QACs as inducers of *lfrA* transcription, we pretreated wildtype *M. smegmatis* with subinhibitory concentrations of QACs and looked at the expression levels of *lfrA* using RT-qPCR. Ethidium bromide was used as a positive control as it has a robust impact on increasing expression of *lfrA* in *M. smegmatis* (30). Ethidium bromide was used at 0.1 times its MIC (0.8 µg/ml) and BKC and BTC were used at either 0.1 or 0.25 times their respective MICs. The RT-qPCR results indicated no significant change in expression of *lfrA* when *M. smegmatis* was treated with BKC or BTC compared to the ethidium bromide treated cells (**Fig. 5A**). Given the increased expression of *lfrA* by ethidium bromide, we wondered if inducing *lfrA* expression using ethidium bromide could increase tolerance of wildtype *M. smegmatis* to BKC or BTC. To test this, we made Middlebrook 7H10 agar plates containing both ethidium bromide (0.8 µg/ml) and BKC or BTC (1 µg/ml) and analyzed tolerance using colony size. When ethidium bromide alone was added to the 7H10 agar, there was a slight growth defect observed with the average colony size dropping to 3.0 mm^2^ compared to the average of 4.5 mm^2^ on normal 7H10 plates. When wildtype *M. smegmatis* was grown on 7H10 agar containing ethidium bromide and the QACs, we saw a substantial increase in tolerance to both BKC and BTC. No colonies were observed on the BKC-only plates, but when ethidium bromide was added, some colonies grew to the average colony area of 0.2 mm^2^ (**Fig. 5B**). When BTC was tested, the mean colony area of wildtype increased from 0.1 to 2.3 mm^2^ upon addition of ethidium bromide (**Fig. 5B**). Calculated survival ratios showed a similar pattern of increased tolerance, increasing from 0 to 0.09 for BKC and 0.48 to 0.91 for BTC (**Fig. 5C**).

**Figure 5.**
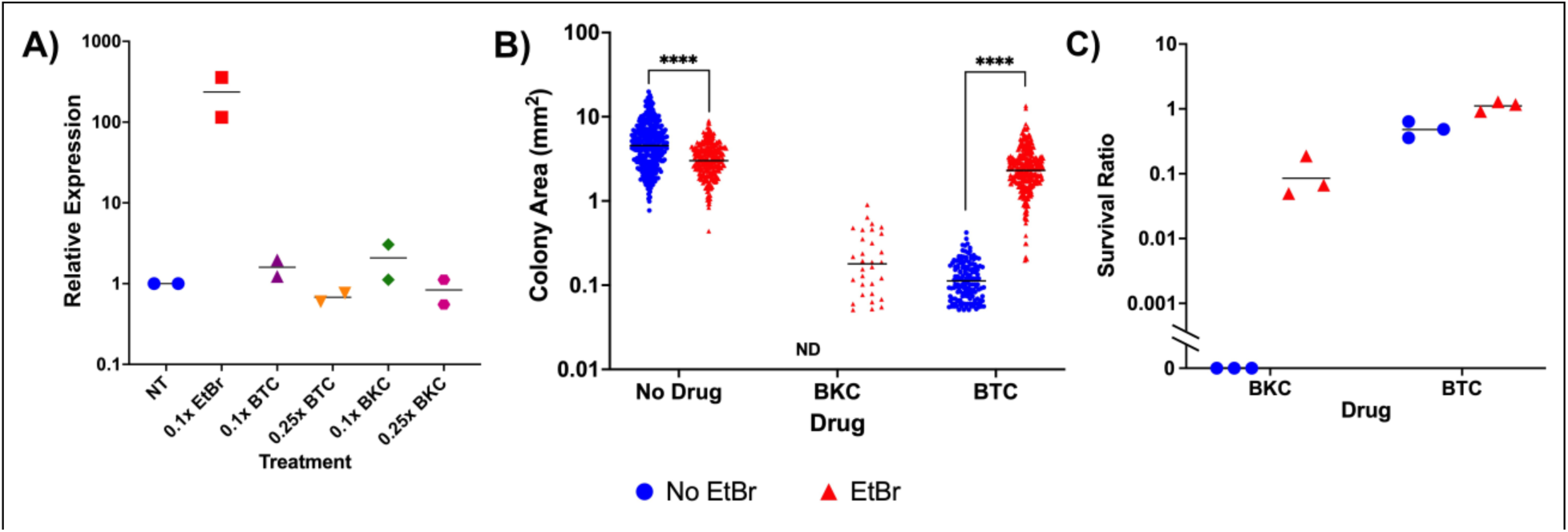
Inducible expression of *lfrA* using sub-MIC levels of ethidium bromide confers tolerance to wildtype *M. smegmatis* against BKC and BTC. **A)** Relative expression of *lfrA* normalized to expression of the housekeeping gene, *gyrB*, compared across treatment groups. Wildtype *M. smegmatis* was treated with 0.8 μg/ml ethidium bromide, 0.2 or 0.5 μg/ml BTC, or 0.02 or 0.05 μg/ml BKC to test inducibility of *lfrA* expression. **B)** Colony size analysis of wildtype *M. smegmatis* with or without ethidium bromide on Middlebrook 7H10 agar plates containing 1 μg/ml of BKC or BTC. Statistical significance was determined using a Kruskal-Wallis test for 300 randomly selected colony measurements (when more than 300 colonies were available), followed by a Dunn’s test to determine *P* value. For the no drug group; n = 684 for no EtBr, n = 730 for EtBr. For BKC; n = 0 for no EtBr, n = 70 for EtBr. For BTC; n = 331 for no EtBr, n = 811 for EtBr. ****, p < 0.0001. Statistical comparison was not done for BKC due to lack of colonies without ethidium bromide (ND, not detected). **C)** Survival ratio of wildtype *M. smegmatis* calculated from colony size analysis shown in panel B. Ratios were calculated using the total number of colonies observed on plates containing BKC or BTC compared to the number on the no drug control plate.

### Ethidium bromide has a minimal effect on efflux pump expression and QAC tolerance in *M. abscessus*

Directly upstream of *MAB_2958* in the *M. abscessus* genome is a gene encoding for a putative transcriptional regulator in the TetR family (*MAB_2957c*). Therefore, we wondered if the expression of *MAB_2958* may be induced by ethidium bromide as in *M. smegmatis*. Using the published MIC value of 128 µg/ml (36), we used 0.1 times (12.8 µg/ml) and 0.5 times (64 µg/ml) the MIC of ethidium bromide to test its effect on *MAB_2958* expression. We found a minimal increase in expression of *MAB_2958* at both concentrations of ethidium bromide, with a larger increase observed at 0.5 times the MIC (**Fig. 6A**). This increase in expression was significantly less than what was seen in *M. smegmatis*, but to investigate if the observed increase was enough to confer tolerance to BKC and BTC, we tested wildtype *M. abscessus* treated with 0.1 times the MIC of ethidium bromide. We saw that the presence of ethidium bromide in the agar with BKC or BTC had little to no effect on tolerance to BKC or BTC. The mean colony area decreased slightly when ethidium bromide was added to BTC plates (0.4 to 0.3 mm^2^), and only slightly increased from 0.9 to 1.1 mm^2^ for BKC (**Fig. 6B**). Interestingly, when we examined the survival ratio, we observed the opposite effect on survival for the BTC plates. The number of colonies on the plate, and therefore the survival ratio, increased when ethidium bromide was added to BTC plates, despite the mean colony area being slightly smaller. The BKC survival ratio illustrates a similar picture as the colony morphology assay, with little change observed when ethidium bromide was added to the plates (**Fig. 6C**).

**Figure 6.**
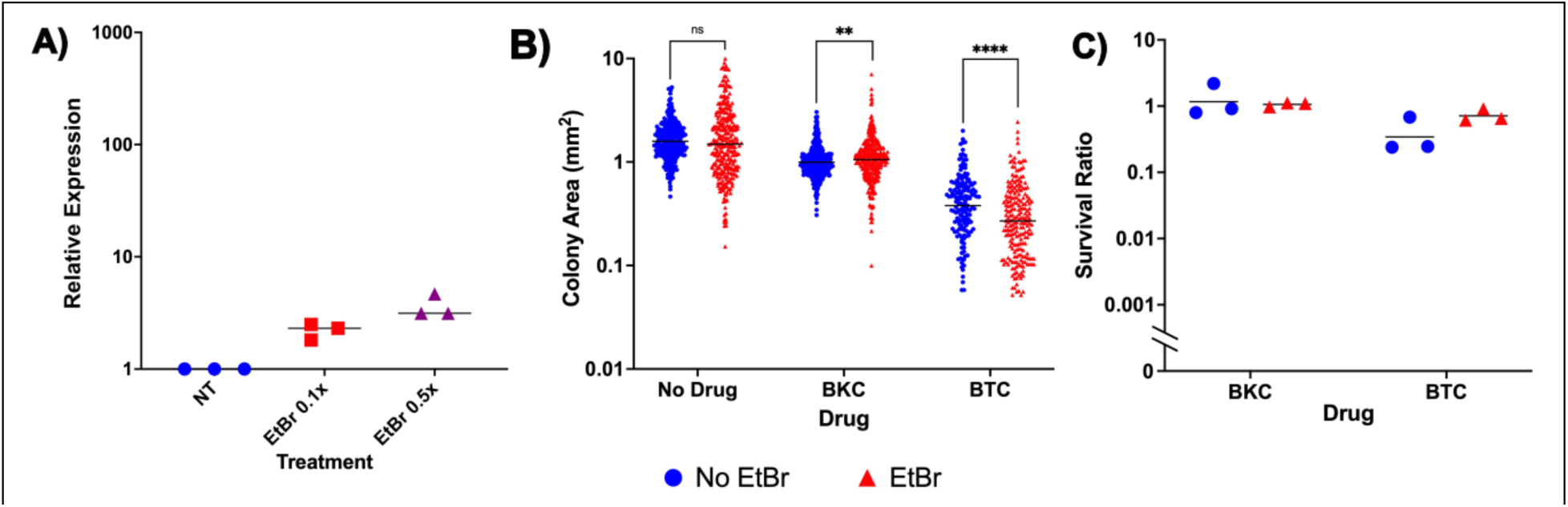
Expression of *MAB_2958* using sub-MIC levels of ethidium bromide does not confer tolerance against BKC and BTC in *M. abscessus*. **A)** Relative expression of *MAB_2958* normalized to expression of the housekeeping gene, *gyrB*, compared across treatment groups. Wildtype *M. abscessus* was treated with 12.8 or 64 μg/ml ethidium bromide to test inducibility of *MAB_2958* expression. **B)** Colony size analysis of wildtype *M. abscessus* with or without ethidium bromide on Middlebrook 7H10 agar plates containing 2.5 μg/ml BKC or 5 μg/ml of BTC. Statistical significance was determined using a Kruskal-Wallis test for 300 randomly selected colony measurements (when more than 300 colonies were available), followed by a Dunn’s test to determine *P* value. For the no drug group; n = 1,563 for no EtBr, n = 1,137 for EtBr. For BKC; n = 1,819 for no EtBr, n = 1,213 for EtBr. For BTC; n = 825 for no EtBr, n = 816 for EtBr. ****, *P* < 0.0001; **, *P* < 0.01; ns, not significant. **C)** Survival ratio of wildtype *M. smegmatis* calculated from colony size analysis shown in panel B. Ratios were calculated using the total number of colonies observed on plates containing BKC or BTC compared to the number on the no drug control plate.

## Discussion

Increased use of QACs for their antibacterial and antiviral properties within healthcare and industrial settings has raised concern surrounding acquired bacterial tolerance to these compounds (9, 17). Bacterial populations can evolve to withstand levels of QACs found in environmental samples, as well as the concentrations encountered in products available to consumers. Mutations related to membrane components, porin expression and structure, and efflux activity often confer these observed changes in susceptibility (11).

In this study, we demonstrated the role of efflux pumps in QAC tolerance across two mycobacterial species. Approximately one third of the isolated *M. smegmatis* transposon mutants tolerant to either BKC or BTC had transposon insertions disrupting *lfrR* (**Table 2 and 3**), the gene encoding for the transcriptional repressor of *lfrA.* Mutants harboring disruptions in *lfrR* upregulated *lfrA* and displayed an increased tolerance to BKC and BTC (**Fig. 2A and 2C**). Isolation of these QAC-tolerant mutants is consistent with studies conducted in other bacterial species, with efflux pumps often playing a prominent role in antibiotic and disinfectant tolerance (43, 44). As suggested by Boyce (21), the terms resistance and tolerance are not consistently used in literature, but given the commercial products often containing mg per ml concentrations of QACs, we considered these *lfrA*-overexpressing mutants we reported here to be tolerant rather than resistant to QACs.

Efflux pumps in *M. abscessus* frequently cause antibacterial resistance, with different efflux pump-encoding genes being implicated in resistance to clofazimine, bedaquiline, clarithromycin, and other antimycobacterial compounds (35–41). A homolog of *lfrA* in *M. abscessus* is encoded by *MAB_2958,* and the gene product shares 39.42% amino acid identity with LfrA. Overexpression of *MAB_2958* conferred *M. smegmatis* tolerance to BKC and BTC (**Fig. 3D-E**). Furthermore, knocking down *MAB_2958* expression in *M. abscessus* increased susceptibility to BKC and BTC, demonstrating the similar function of this efflux pump and LfrA in conferring tolerance to QACs (**Fig. 4B**). Therefore, we suggest that *MAB_2958* is the ortholog of *M. smegmatis lfrA*.

Multiple genomic loci in both *M. smegmatis* and *M. abscessus* encode efflux transporters associated with TetR-family transcriptional regulators (4, 30, 41, 45–47). As previously mentioned, LfrR represses the expression of the efflux pump LfrA, but this repression is conditional. During exposure of *M. smegmatis* to certain antimicrobial compounds, *lfrA* expression is upregulated and temporary resistance is conferred through the action of the efflux pump. Not all compounds that are effluxed by LfrA are capable of inducing its expression, but compounds like ethidium bromide or acriflavine are both substrates of LfrA and inducers of its expression through physical interaction with LfrR (30). We find here that while BKC and BTC appear to be effluxed by LfrA, they do not induce expression of the efflux pump (**Fig. 5A**). This finding is similar to what was observed with ciprofloxacin, as it has no impact on expression of *lfrA* but is a substrate of the pump (30). Treatment with sublethal concentrations of ethidium bromide significantly increased expression of *lfrA* in wildtype *M.* smegmatis, conferring increased tolerance to BKC and BTC as a result (**Fig. 5A-B**). The inducible nature of mycobacterial efflux pumps raises concerns about the presence of inducers in the environment, which could predispose mycobacteria to increased tolerance to disinfectants.

The presence of a putative TetR-family transcriptional repressor (*MAB_2957c*) upstream of *MAB_2958* in the *M. abscessus* genome suggested that expression of *MAB_2958* may also be inducible, similar to *M. smegmatis lfrA*. We observed a slight increase in levels of *MAB_2958* expression when *M. abscessus* was exposed to sublethal concentrations of ethidium bromide; however, given a small change in expression levels, there was no significant impact on tolerance to BKC or BTC (**Fig. 6B**). Transcriptomic data shows the transcriptional start site of *MAB_2958* positioned directly upstream of a putative TetR operator sequence, suggesting that *MAB_2958* is regulated by MAB_2957c (48). The minimal observed increase in expression of *MAB_2958* upon ethidium bromide exposure suggests that MAB_2957c may recognize substrates other than ethidium bromide that more effectively relieve repression. Further work is needed to elucidate what substrates may induce expression of *MAB_2958*.

Overall, our work identifies the LfrA efflux pump as a contributor to QAC tolerance in *M. smegmatis* and *M. abscessus*. The inducible nature of this efflux pump indicates that further studies on the molecular mechanism may reveal new strategies to control QAC tolerance in clinically relevant NTM pathogens.

## Materials and Methods

### Growth and Chemical Treatment

*M. smegmatis* mc^2^155 and *M. abscessus* (ATCC 19977) cells were grown in Middlebrook 7H9 broth supplemented with 15 mM NaCl, 0.2% (w/v) glucose, 0.2% (v/v) glycerol, and 0.05% (v/v) Tween-80, and incubated at 37°C with shaking at 130 rpm until mid-log phase (OD_600_ = 0.5- 1.0). Kanamycin was added at a final concentration of 20 µg/ml for *M. smegmatis* seed cultures of overexpression strains to ensure maintenance of the expression vector. For colony growth, serially diluted planktonic cultures were spread evenly on Middlebrook 7H10 agar plates, and plates were incubated at 37°C for 2 days. Colonies were imaged using Amersham ImageQuant 800 (Cytiva) and colony area was determined using ImageJ Software (49).

### Resazurin Assay for MIC

In a 96-well plate, the compound of interest was inoculated into the first column and was then serially diluted twofold from the desired starting concentration to the 10th column using complete Middlebrook 7H9 medium (as described above). Frozen stocks of mycobacterial strains of a known CFU/ml were thawed and diluted to 2.5x10^6^ CFU/ml for *M. smegmatis* or 1.0x10^6^ CFU/ml for *M. abscessus.* The appropriate strain was then inoculated into columns one to eleven, leaving the 12th column absent of cells to blank the instrument. The cells were incubated with the compound at 37°C for 24 hours. 20 µl of 0.015% resazurin dye was added to each well of the plate and the plate was incubated at 37°C for 8 hours. After incubation with the dye, the microplate was read at 570 and 600 nm using a BioTek Epoch Microplate Spectrophotometer. The % redox was then calculated using [(O2*A_570_ cell 1 - O1*A_600_ cell 1) / (O2*A_570_ no drug - O1*A_600_ no drug)] * 100%, with O1 and O2 being the molar extinction coefficients of resazurin in its oxidized form at 570 and 600 nm. A nonlinear regression fit was performed using GraphPad Prism (version 10.6.0 for macOS, GraphPad Software, Boston, MA) to determine the IC_50_ and IC_90_.

### Transposon Mutant Library Generation

A transposon mutant library was prepared by transfecting *M. smegmatis* mc^2^155 with ΦMycoMarT7 phage, harboring a transposable element that carries a kanamycin resistance cassette and inserts semi-randomly into TA sites within the genome. 2×10^11^ PFU of ΦMycoMarT7 phage was mixed with 100 mL of log phase (optical density at 600 nm of 0.7-1.0) *M. smegmatis* and incubated for 4 hours at 37°C, a non-permissive temperature at which the phage is lysogenic and not lytic, allowing the Himar1 transposase to insert phage DNA randomly into the *M. smegmatis* genome. The transduced culture was then washed twice with PBS + 0.05% Tween 80 and plated on Middlebrook 7H10 medium supplemented with 0.5% glycerol, 0.05% Tween 80, and 50 μg/mL of kanamycin and incubated for 2-3 days at 37 °C, yielding ∼10^5^ transposon mutant colonies. Colonies were then scraped and resuspended in 7H9 + 15% glycerol and stored at -80°C.

### Transposon Mutant Isolation and Characterization

Transfected *M. smegmatis* mc^2^155 cells were plated on Middlebrook 7H10 agar plates containing a final concentration of 1 µg/ml of BKC and 2.5 or 5 µg/ml of BTC. Wildtype *M. smegmatis* mc^2^155 cells were also plated on the same concentrations to ensure any colonies observed from the transfected cells were mutants. Plates were incubated at 37°C for three to four days, and the growth was checked each day. Colonies were picked as they appeared on the plates and were streaked to isolate colonies on Middlebrook 7H10 agar plates containing 20 µg/ml kanamycin.

To determine the site of transposon insertion for each isolated mutant, we used a series of arbitrarily primed PCR reactions to amplify the genome region surrounding the transposon insertions. The first round of PCR amplified a fragment from *M. smegmatis* genomic DNA using a reverse primer that mapped to the beginning of the transposon insert (5’- CGCTTCCTCGTGCTTTACGGTATCG) and a forward primer that mapped to a random location within the *M. smegmatis* genome (5’-GGCCAGCGAGCTAACGAGACNNNNNNNNN). The second round of PCR used the first-round reaction products as a template and was performed using a set of nested primers with the forward primer mapping to the same site as the random primer from the first round (5’-GGCCAGCGAGCTAACGAGAC) and the reverse primer mapping closer to the beginning of the transposon insert (5’-CGCCTTCTTGACGAGTTCTTCTGA or 5’-GACCGGGGACTTATCAGCCA).

The resulting PCR product was purified using the Qiagen QIAquick PCR clean up kit and the purified fragment was ligated into pUC19. The resulting constructs were transformed into XL10-Gold competent *Escherichia coli* cells, and a correct clone was chosen using X-Gal-IPTG blue-white colony screening. Plasmids were sequenced using a universal U-19mer_Primer by Psomagen (Rockville, Maryland) and resulting sequencing results were run through BLAST to find homologous regions in the *M. smegmatis* mc^2^155 genome.

### Zone of Inhibition Assay

Planktonic cultures of *M. smegmatis* mc^2^155 cells and isolated transposon mutants were grown to late log phase. A 1 ml aliquot was removed from each culture, and a sterile cotton swab was used to create a lawn of bacteria on Middlebrook 7H10 agar plates. The disks containing the drug of interest were created using Whatman paper and sterilized tweezers were used to dip each disk into a solution of BKC (1 mg/ml) or BTC (5 mg/ml). The disks were placed in triplicate on each plate in a triangle formation. The plates were incubated at 37°C for three days and the diameter of each zone of inhibition was measured for each plate using a ruler.

### Construction of Expression Vectors

pMUM418 – To create an expression vector for LfrA tagged with an HA epitope at the C-terminus, the *lfrA* coding region (*MSMEG_6225*) was amplified from *M. smegmatis* mc^2^155 genomic DNA using primers carrying NdeI and ScaI restriction sites (forward: 5’- TTTTCCCC<u>CATATG</u>TCCACCTGCATCGAGGGC-3’; reverse: 5’- TTTAAA<u>AGTACT</u>GCGCCTGAACGCCACACC-3’). The resulting PCR product was digested with NdeI and ScaI and ligated into NdeI and ScaI-digested pMUM098 (50).

pMUM441 - To create an expression vector for MAB_2958 C-terminally tagged with an HA epitope, the *MAB_2958* coding region was amplified from *M. abscessus* genomic DNA using primers carrying NdeI and ScaI restriction sites (forward: 5’- TATCGTTA<u>CATATG</u>ATGACCAGCTGTAAGTCCACTG-3’; reverse: 5’- GGTTTTCA<u>AGTACT</u>GTCCTGGGTGCGGCGCATC-3’). The resulting PCR product was digested with NdeI and ScaI and ligated into NdeI and ScaI-digested pMUM098.

After ligation of the plasmid, constructs were transformed into XL10-Gold competent *Escherichia coli* cells, and a correct clone was confirmed following restriction enzyme digestions and Sanger sequencing. Plasmids were electroporated into wildtype *M. smegmatis* mc^2^155 using standard protocols (33) and kanamycin-resistant clones were isolated.

### CRISPRi Knockdown of MAB_2958

To create an aTc-inducible CRISPRi knockdown strain of *MAB_2958*, top and bottom guide RNAs targeting *MAB_2958* were annealed at 95°C for 2 minutes followed by a ramp down by 0.1°C/s until 25°C in an annealing buffer (50 mM Tris (pH 7.5), 50 mM NaCl, and 1 mM EDTA) and then diluted 1:100 in deionized water. pIRL58 (Addgene plasmid # 166886) containing an L5 attP region, kanamycin resistance cassette, and Sth1dCas9 under a TetR-regulated promoter was digested using BsmBI, and the diluted annealed guide RNAs were ligated into the BsmBI-digested pIRL58. The construct was transformed into XL10-Gold competent *E. coli* cells, and a correct clone was confirmed following restriction enzyme digestions and Sanger sequencing, becoming pMUM443. pMUM443 was electroporated along with pIRL19 (Addgene plasmid # 163634), encoding for an L5 integrase, into wildtype *M. abscessus* using standard protocols (33) and kanamycin-resistant clones were isolated.

### SDS-PAGE and Western Blotting

Cell lysates were prepared by bead-beating as previously described (51). Protein samples were mixed with reducing loading dye and kept on ice for 30 minutes. Proteins in the samples were separated on SDS-PAGE (10% separating gel) at 110 V. For western blotting, proteins on the gel were transferred overnight onto polyvinylidene difluoride (PVDF) membrane, and sandwiched between Whatman papers (Bio-Rad) in a transfer buffer (25mM Tris-HCl (pH 8.3), 192mM glycine, 0.1% SDS (w/v)) at 14 V on ice. After the transfer, the membrane was blocked for an hour in blocking buffer (5% skim milk in PBS + 0.05% Tween-20 (PBST)). The membrane was then incubated with the primary mouse anti-HA antibody (Millipore Sigma) at a final concentration of 0.5 µg/mL for two hours. The membrane was washed in PBST for 10 min three times and then incubated with the secondary sheep anti-mouse IgG antibody conjugated with horseradish peroxidase (GE Healthcare) at a 1:2,000 dilution for one hour. The membrane was washed again and developed with homemade chemiluminescence reagent (2.24 mM luminol, 0.43 mM *p*-coumaric acid, and 0.0036% H_2_O_2_ in 100mM Tris-HCl (pH 9.35)), and chemiluminescence signals were recorded using Amersham ImageQuant 800 (Cytiva).

### RNA Extraction

RNA was extracted and purified from the cell lysate as previously described (26, 52, 53). Cell culture was centrifuged at 3220x *g* for 10 min. The wet pellets (400 mg) were resuspended in 1 ml of TRIzol (Fisher Scientific). Cells were lysed with 0.5 ml of DNase/RNase-free zirconia beads using a BeadBug microtube homogenizer (Benchmark Scientific) at room temperature with beating at 4000 rpm for 1 min, followed by resting on ice for 2 min. The bead homogenization was performed three times in total and followed by a 5-min incubation at room temperature. The samples were then centrifuged for 30 s at 10,000x *g* at room temperature and the top aqueous layer was harvested for chloroform wash and isopropanol precipitation of RNA. The purified RNA was then concentrated using an RNA Clean and Concentrator kit by following the manufacturer’s protocol (Zymo Research). Two micrograms of RNA were used to synthesize cDNA using Maxima H minus reverse transcriptase (ThermoFisher) and 1 μM random primers (ThermoFisher) in accordance with the manufacturer’s instructions.

### Quantitative Reverse Transcription PCR

For each 20-μl reaction mixture, 10 μl of the Power Track SYBR Green Master mix (Applied Biosystems) was mixed with cDNA and primers to achieve the final concentrations of 1 ng/μl and 400 nM, respectively. For a housekeeping gene, we used *M. smegmatis gyrB* (*MSMEG_0005*) as before (5′-TATTCGGAGTCGGTGCACAC-3′ and 5′- CTTGTCCTTGGCATACCGGT-3′) (26, 53), or the *gyrB* homolog in *M. abscessus* (*MAB_0006*) (5’-ATGACGCAGCTACATGCC-3’ and 5’-ACCTGTTGCCACTCGAATC-3). To amplify *lfrA* (*MSMEG_6225*) and *MAB_2958*, we used the following primer pairs, respectively: 5′-TGTCCAACGACACCATCG-3′ and 5′-GGTAGAACGCCGTGAAGAT-3′; and 5′- CTCGGTTTCGACGTGCT-3′ and 5′-CCAAGAGCGATGTGACGAA-3′. Quantitative PCR was performed on the Applied Biosystems QuantStudio 5 Real Time PCR System with the following program: 95°C for 10 min, followed by 40 cycles of incubations at 95°C for 30 s, 62°C for 30 s, and 72°C for 30 s. The 40 cycles of amplification were followed by 95°C for 10 min, 65°C for 5 s, and 95°C for 15 s. Data were analyzed to determine the 2^−ΔΔ*CT*^ (where *CT* is the threshold cycle).

## Acknowledgements

We thank Andrea Rodríguez-Sánchez and others in the Morita lab for discussion and help. This study was partially supported by the University of Massachusetts Amherst Commonwealth Honors College Honors Research Grants to A.A.A and P.H.B.

## Data Availability

Most data are provided in the manuscript. Any available raw data not provided in the manuscript are provided upon request.

